# Neutralizing antibody response induced by XFG monovalent mRNA vaccines against SARS-CoV-2 variants in adults and children

**DOI:** 10.64898/2026.12.07.771874

**Authors:** Keiya Uriu, Yu Kaku, Shusuke Kawakubo, Ziyi Guo, Mizuka Fujiwara, Naoya Itoh, Hironori Satoh, The Genotype to Phenotype Japan (G2P-Japan) Consortium, Kei Sato

## Abstract

Since the emergence of the SARS-CoV-2 Omicron variant in late 2021, Omicron has continuously evolved into a variety of sublineages. Following the emergence of JN.1 in 2023, several descendants, including LP.8.1, NB.1.8.1 and XFG, have emerged In addition to these JN.1-derived variants, BA.3.2, a descendant of Omicron BA.3, has attracted considerable attention because of its profound immune evasion ability. The continued evolution of SARS-CoV-2 underscores the importance of assessing vaccine-induced humoral immunity against newly emerging variants, including PQ.16.1.1. Variant-adapted vaccines have been developed and deployed worldwide to mitigate the public health impact of continuously evolving SARS-CoV-2 variants. Although the humoral immune responses induced by variant-adapted vaccines have been extensively investigated in adults, age-associated differences in vaccine-induced cross-neutralizing antibody responses remain incompletely understood. Here, we investigated the humoral immunity induced by XFG-based vaccine against a panel of ten SARS-CoV-2 variants, including BA.3.2 and PQ.16.1.1, in adults and children. To assess the difference in the neutralizing antibody responses induced by XFG-based vaccination in adults and children, we obtained sera from adults aged 25–57 years and children aged 12–15 years who received an XFG-based monovalent mRNA vaccine. We collected sera before and 3–4 weeks after vaccination and then performed a neutralization assay using these sera with pseudoviruses bearing SARS-CoV-2 variant S proteins of B.1.1, Delta, BA.2, XBB.1.5, JN.1, LP.8.1, NB.1.8.1, XFG, BA.3.2 and PQ.16.1.1. In adults, the 50% neutralization titers (NT50s) of the sera against all variants tested were significantly increased after vaccination, except for B.1.1, Delta, and BA.3.2. On the other hand, the NT50 of the sera against all variants, including B.1.1, Delta, and BA.3.2, were significantly increased after vaccination in children. Among the variants tested, the greatest fold increase in NT50 was observed against XFG, the vaccine antigen, in both age groups. In addition, XFG-based vaccination elicited greater fold increases in neutralization titers against JN.1 and its descendants, including LP.8.1, NB.1.8.1 and PQ.16.1.1, than against the pre-JN.1 variants (B.1.1, Delta, BA.2 and XBB.1.5) and BA.3.2. Interestingly, the fold increases in NT50 tended to be greater in children than in adults across the variants tested. However, these observations should be interpreted with caution, given the potential influence of not only age but also baseline humoral immunity shaped by prior infection and vaccination histories. A recent study demonstrated that the absence of immune imprinting by the ancestral SARS-CoV-2 strain in children was associated with impaired neutralization of BA.3.2-related lineages. Given that all children in our cohort had previously received ancestral Wuhan strain-based vaccines, it would be of particular interest to investigate whether XFG-based vaccination can elicit cross-neutralizing antibodies against antigenically distant variants in children with pre-existing immunity to the ancestral strain but no pre-existing immunity to Omicron variants, including BA.3.2.

## Text

Since the emergence of the SARS-CoV-2 Omicron variant in late 2021, Omicron has continuously evolved into a variety of sublineages. Following the emergence of JN.1 in 2023, several descendants, including LP.8.1, NB.1.8.1 and XFG, have emerged (**Figure A**). In addition to these JN.1-derived variants, BA.3.2, a descendant of Omicron BA.3, has attracted considerable attention because of its profound immune evasion ability1. The continued evolution of SARS-CoV-2 underscores the importance of assessing vaccine-induced humoral immunity against newly emerging variants, including PQ.16.1.1.

Variant-adapted vaccines have been developed and deployed worldwide to mitigate the public health impact of continuously evolving SARS-CoV-2 variants. Although the humoral immune responses induced by variant-adapted vaccines have been extensively investigated in adults2-4, age-associated differences in vaccine-induced cross-neutralizing antibody responses remain incompletely understood. Here, we investigated the humoral immunity induced by XFG-based vaccine against a panel of ten SARS-CoV-2 variants, including BA.3.2 and PQ.16.1.1, in adults and children.

To assess the difference in the neutralizing antibody responses induced by XFG-based vaccination in adults and children, we obtained sera from adults aged 25–57 years (**Figure B, top**) and children aged 12–15 years (**Figure B, bottom**) who received an XFG-based monovalent mRNA vaccine. We collected sera before and 3– 4 weeks after vaccination and then performed a neutralization assay using these sera with pseudoviruses bearing SARS-CoV-2 variant S proteins of B.1.1, Delta, BA.2, XBB.1.5, JN.1, LP.8.1, NB.1.8.1, XFG, BA.3.2 and PQ.16.1.1.

In adults, the 50% neutralization titers (NT50s) of the sera against all variants tested were significantly increased after vaccination (1.9-fold to 5.3-fold, P < 0.01) (**Figure B, top**), except for B.1.1, Delta, and BA.3.2. On the other hand, the NT50 of the sera against all variants, including B.1.1, Delta, and BA.3.2, were significantly increased after vaccination in children (2.3-fold to 7.9-fold, P < 0.01) (Figure B, bottom) Among the variants tested, the greatest fold increase in NT50 was observed against XFG, the vaccine antigen, in both age groups (**Figure B**). In addition, XFG-based vaccination elicited greater fold increases in neutralization titers against JN.1 and its descendants, including LP.8.1, NB.1.8.1 and PQ.16.1.1, than against the pre-JN.1 variants (B.1.1, Delta, BA.2 and XBB.1.5) and BA.3.2 (**Figures B and C**). Interestingly, the fold increases in NT50 tended to be greater in children than in adults across the variants tested. However, these observations should be interpreted with caution, given the potential influence of not only age but also baseline humoral immunity shaped by prior infection and vaccination histories.

**Figure.**
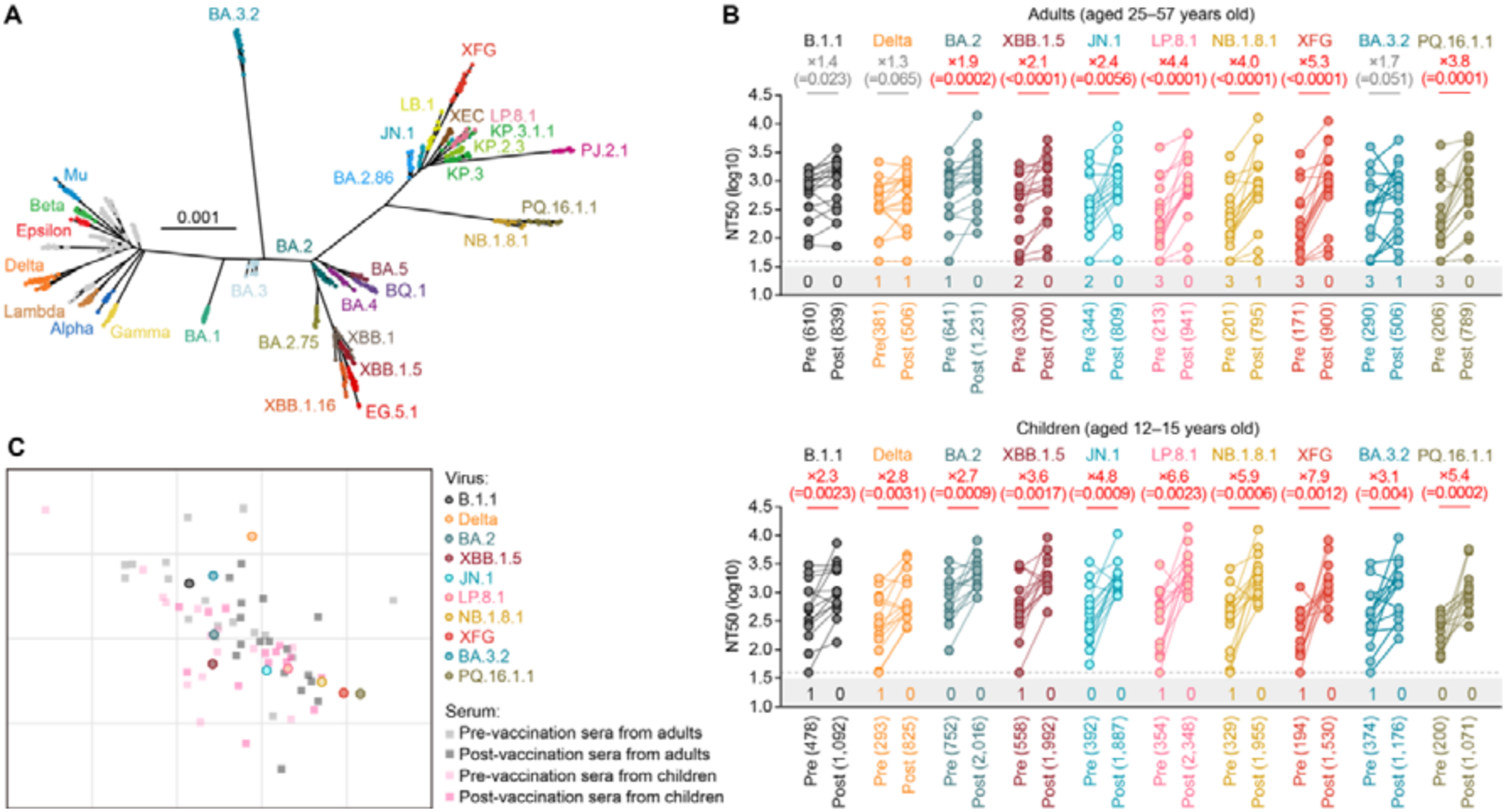
The cross-neutralization induced by XFG monovalent mRNA vaccine **(A)** Maximum likelihood (ML) tree based on the complete genome of representative SARS-CoV-2 sequences. Twenty sequences were randomly sampled from each clade and were included in the analysis. The scale bar represents genetic distance. **(B)** Neutralization assay. Assays were performed with pseudoviruses harboring the spike proteins of SARS-CoV-2 B.1.1, Delta, BA.2, XBB.1.5, JN.1, LP.8.1, NB.1.8.1, XFG, BA.3.2 and PQ.16.1.1. The following two sera were used: XFG-based monovalent mRNA vaccine sera from fully vaccinated adults (two 3-dose vaccinated, one 4-dose vaccinated, five 5-dose vaccinated, six 6-dose vaccinated, three 7-dose vaccinated; seventeen donors in total, average age: 41.5, range: 25–57, 29.4% male) (top), and those from fully vaccinated children (one 2-dose vaccinated, one 4-dose vaccinated, two 5-dose vaccinated, three 6-dose vaccinated, five 7-dose vaccinated, one 8-dose vaccinated and one 10-dose vaccinated; fourteen donors, average age: 13.9, range: 12–15, 64.3% male) (**bottom**). Assays for each serum sample were performed in quadruplicate to determine the NT50 values. Each dot represents one NT50 value for each donor, and the NT50 values for the same donor before (“Pre”) and 3–4 weeks after (“Post”) vaccination are connected by a line. Numbers in parentheses below the graphs indicate the geometric mean NT50 value. The horizontal dashed lines indicate the lowest serum dilution of 40-fold. The number of sera with the NT50 values below the lower detection limit is shown in the figure (under the bottom horizontal dashed line). The limit of detection was calculated as 1.5 shown as a gray area. The fold changes between Pre and Post are indicated as the median of paired NT50s obtained from each individual. The p-values were determined by two-sided Wilcoxon signed-rank tests. Statistically significant fold changes (P < 0.01) are shown in red and marked with an “X”. (C) Antigenic cartography. Antigenic map based on the serum neutralization data from the neutralization assay. Virus positions are represented by closed circles. Both axes represent antigenic distance with one antigenic distance unit (AU) in any direction corresponding to a 2-fold change in NT50 value.

A recent study demonstrated that the absence of immune imprinting by the ancestral SARS-CoV-2 strain in children was associated with impaired neutralization of BA.3.2-related lineages5. Given that all children in our cohort had previously received ancestral Wuhan strain-based vaccines, it would be of particular interest to investigate whether XFG-based vaccination can elicit cross-neutralizing antibodies against antigenically distant variants in children with pre-existing immunity to the ancestral strain but no pre-existing immunity to Omicron variants, including BA.3.2.

### Grants

Supported in part by Nagoya Co-Creation Research Fund (202502006 to Yu Kaku); a Grant from International Joint Usage/Research Center, the Institute of Medical Science, the University of Tokyo (26-3196 to Yu Kaku); the Outstanding Research Group Support Program in Nagoya City University (2530003, to Naoya Itoh); the Department of Clinical Infectious Diseases, Nagoya City University Graduate School of Medical Sciences (to Naoya Itoh); AMED ASPIRE program (25jf0126002 to Kei Sato); AMED SCARDA Japan Initiative for World-leading Vaccine Research and Development Centers “UTOPIA” (JP223fa627001 to Kei Sato); AMED SCARDA Program on R&D of new generation vaccine including new modality application (253fa727002 to Kei Sato); AMED Research Program on Emerging and Re-emerging Infectious Diseases (24fk0108907, 25fk0108690 to Kei Sato); AMED Japan Program for Infectious Diseases Research and Infrastructure (Collaborative Research via Overseas Research Centers) (25wm0225041 to Kei Sato); AMED Japan Program for Infectious Diseases Research and Infrastructure (Collaborative Research via Overseas Research Centers) (25wm0225041 to Kei Sato) ; JSPS KAKENHI fund for the Promotion of Joint International Research (International Leading Research) (JP23K20041 to Kei Sato); JSPS KAKENHI grant-in-aid for Scientific Research C (JP25K10373 to Yu Kaku); JSPS KAKENHI grant-in-aid for Scientific Research A (JP24H00607 to Kei Sato); Mitsubishi UFJ Financial Group, Inc. Vaccine Development grant to Kei Sato); and Takeda Science Foundation (to Yu Kaku and Kei Sato). Naoya Itoh has also received research funding from Shimadzu Corporation.

