## Appendix for "Neutralizing antibody response induced by XFG monovalent mRNA vaccines against SARS-CoV-2 variants in adults and children"

### Supplementary Appendix

#### Table of Contents



| **Contents** | Page |
| --- | --- |
| **Materials and Methods** | 2–4 |
| Ethics statement | |
| Human serum collection | |
| Phylogenetic analysis | |
| Plasmid construction | |
| Cell culture | |
| Pseudovirus preparation | |
| Neutralization assay | |
| Antigenic cartography | |
| **Table S1.** Human vaccination sera used in this study | 5 |
| **Table S2.** Primers in this study | 6 |
| **Table S3.** Raw data of 50% neutralization titer | 7 |
| **Consortia** | 8–9 |
| **Acknowledgments** | 10 |
| **Supplemental References** | 11–12 |

### Materials and Methods

#### Ethics statement

A protocol involving specimens from human subjects recruited at Satoh Clinic was reviewed and approved by the Institutional Review Boards of The Institute of Medical Science, The University of Tokyo (approval IDs: 2022-29-0915). All human subjects provided written informed consent. All protocols for the use of human specimens were reviewed and approved by the Institutional Review Boards of The Institute of Medical Science, The University of Tokyo (approval IDs: 2022-29-0915).

#### Human serum collection

XFG-based monovalent mRNA vaccine sera from fully vaccinated adults (two 3-dose vaccinated, one 4-dose vaccinated, five 5-dose vaccinated, six 6-dose vaccinated, three 7-dose vaccinated; seventeen donors in total, average age: 41.5, range: 25–57, 29.4% male), and those from fully vaccinated children (one 2-dose vaccinated, one 4-dose vaccinated, two 5-dose vaccinated, three 6-dose vaccinated, five 7-dose vaccinated, one 8-dose vaccinated and one 10-dose vaccinated; fourteen donors, average age: 13.9, range: 12–15, 64.3% male). For this study, we collected samples before vaccination and three to four weeks (21–28 days) after vaccination. Sera were inactivated at 56°C for 30 minutes and stored at –80°C until use. The details of the vaccine sera are summarized in **Table S1**.

#### Phylogenetic analysis

The phylogenetic tree was reconstructed as described previously[1], with modifications to incorporate sequences of SARS-CoV-2 lineages that have emerged since that study. Briefly, representative SARS-CoV-2 lineages were defined according to Nextstrain clade assignments, and for each lineage up to 20 whole-genome sequences were retrieved from GISAID (https://gisaid.org/) using the GISAIDR package (https://github.com/Wytamma/GISAIDR), restricted to complete genomes and excluding low-coverage entries. Whole-genome sequences of JN.1, KP.2.3, KP.3, LP.8.1, KP.3.1.1, XEC, LB.1, XFG, NB.1.8.1, BA.3, BA.3.2, PJ.2.1, and PQ.16.1.1 were additionally downloaded from GISAID (data as of December 3, 2026). For these newly added lineages, sequences containing ambiguous nucleotides were removed, and 20 sequences per lineage were randomly sampled. The combined dataset consisted of 789 whole-genome sequences. All sequences were aligned against the Wuhan-Hu-1 reference genome (GenBank accession no. NC_045512.2) using Nextclade v3.14.0[2], yielding a 29,903-nucleotide alignment. A maximum-likelihood phylogenetic tree was inferred with IQ-TREE v2.1.4-beta, COVID edition[3] under the GTR+F+R4 nucleotide substitution model with

1,000 ultrafast bootstrap replicates. To exclude sequences with anomalously long terminal branches, which can indicate sequencing or assembly artifacts, tips whose external branch lengths exceeded the mean plus two standard deviations of all external branch lengths were pruned from the tree in python v 3.12.11 using ETE3 v 3.1.3[4]. The resulting tree comprised 757 tips. The tree was visualized in an unrooted layout in R v 4.6.2 using the ggtree package v 4.2.1[5], with tips colored according to their Pango lineage assignments.

#### Plasmid construction

Plasmids expressing the SARS-CoV-2 spike (S) proteins of B.1.1, Delta, BA.2, XBB.1.5, JN.1, LP.8.1, NB.1.8.1, XFG, and BA.3.2 were prepared in our previous studies.[6-14] A plasmid expressing the S protein of PQ.16.1.1 was generated by site-directed overlap extension PCR using pCAGGS-SARS-CoV-2 NB.1.8.1 S as the template and the primers listed in **Table S2**. The resulting PCR fragment was subcloned into the KpnI-NotI site of the pCAGGS vector[15] using In-Fusion HD Cloning Kit (Takara, Cat# Z9650N). Nucleotide sequences were determined by DNA sequencing services (Eurofins), and the sequence data were analyzed by SnapGene software v6.1.1 (www.snapgene.com).

#### Cell culture

The Lenti-X 293T cells (Takara, Cat# 632180) and HOS-ACE2/TMPRSS2 cells (kindly provided by Dr. Kenzo Tokunaga), a derivative of HOS cells (a human osteosarcoma cell line; ATCC CRL-1543) stably expressing human ACE2 and TMPRSS2[16,17] were maintained in Dulbecco’s modified Eagle's medium (DMEM) (high glucose) (Wako, Cat# 044-29765) containing 10% fetal bovine serum (Sigma-Aldrich Cat# 172012-500ML), 100 units penicillin and 100 µg/ml streptomycin (Sigma-Aldrich, Cat# P4333-100ML).

#### Pseudovirus preparation

Pseudoviruses were prepared as previously described.[10-14] Briefly, lentivirus (HIV-1)-based, luciferase-expressing reporter viruses were pseudotyped with the SARS-CoV-2 S. One prior day of transfection, the LentiX-293T cells were seeded at a density of $2 \times 10^6$ cells. The LentiX-293T cells were cotransfected with 1 µg psPAX2-IN/HiBiT (a packaging plasmid encoding the HiBiT-tag-fused integrase[16], 1 µg pWPI-Luc2 (a reporter plasmid encoding a firefly luciferase gene[18] and 500 ng plasmids expressing parental S or its derivatives using TransIT-293 transfection reagent (Mirus, Cat# MIR2704) according to the manufacturer's protocol. Two days post transfection, the culture supernatants were harvested and filtrated. The pseudoviruses were harvested and stored at –80°C until use after filtration.

#### Neutralization assay

Neutralization assays were performed previously described[10-14] and mainly conducted by a semi-automated high-throughput method using Fluent780 (Tecan)[10-14,19] The SARS-CoV-2 spike pseudoviruses (counting ~100,000 relative light units) and serially diluted (40-fold to 29,160-fold dilution at the final concentration) heat-inactivated sera were manually prepared in a 2 ml 96-well plate (Greiner, Cat# 780271) and in 96-well microplates (ThermoFisher Scientific, Cat# 168136), respectively. The pseudoviruses were dispensed and mixed with the sera in 384-well plates (ThermoFisher Scientific, Cat# 164610) on Fluent780 (Tecan). Pseudoviruses without sera were included as controls. After incubation at 37°C for 1 hour, HOS-ACE2/TMPRSS2 cells (6,000 cells/30 µL) were added to the 20 µL mixture of pseudovirus and serum in the 384-well white plate on the device. Two days post infection, the infected cells were lysed with a Bright-Glo luciferase assay system (Promega, Cat# E2620) on Fluent780 (Tecan), and the luminescent signal was measured and processed using an Infinite200 and a Magellan (Tecan). The assay of each serum sample was performed in quadruplicate, and the 50% neutralization titer (NT50) was calculated using Prism 9 (GraphPad Software). The limit of detection (LOD) is determined to be 30 based on our previous report.[13,14] The raw data of $NT_{50}$ in this study were summarized in **Table S3**.

#### Antigenic cartography

Based on the 50% neutralization titers, the antigenic cartography of the viruses and vaccine sera was depicted with the method described by Smith *et al.*[20] using the Racmacs v1.1.35 on R v4.2.2 (https://www.r-project.org/) with 500 optimization runs.

#### Data availability

All SARS-CoV-2 genome sequences and associated metadata used in this study are available from GISAID (https://gisaid.org/) under EPI_SET ID: EPI_SET_261207xd (https://doi.org/10.55876/gis8.261207xd).

**Table S1. Human vaccination sera used in this study**

| XEC vaccine manufacturers | Donor ID | Sex | Age | Date of 1st vaccination (YYYY-MM-DD) | Date of 2nd vaccination (YYYY-MM-DD) | Date of 3rd vaccination (YYYY-MM-DD) | Date of 4th vaccination (YYYY-MM-DD) | Date of 5th vaccination (YYYY-MM-DD) | Date of 6th vaccination (YYYY-MM-DD) | Date of 7th vaccination (YYYY-MM-DD) | Date of 8th vaccination (YYYY-MM-DD) | Date of 9th vaccination (YYYY-MM-DD) | Date of 10th vaccination (YYYY-MM-DD) | Date of sampling (before vaccination) (YYYY-MM-DD) | Date of XFG vaccination (YYYY-MM-DD) | Date of sampling (after vaccination) (YYYY-MM-DD) | Time interval between vaccination and the second sampling | Prior infection? (YYYY-MM-DD) |
|---|---|---|---|---|---|---|---|---|---|---|---|---|---|---|---|---|---|---|
| Pfizer/BioNTech | 26D001 | Male | 31 | NA | 2023-02-15 (M,BA4/5) | 2024-10-03 (JN1) | 2025-09-30 (LP81) | – | – | – | – | – | – | 2026-10-06 | 2026-10-06 | 2026-10-27 | 21 | – |
| Pfizer/BioNTech | 26D002 | Male | 29 | 2021-07-27 (M) | NA | 2022-07-10 (P) | 2023-01-18 (P,BA4/5) | 2024-10-03 (JN1) | 2025-09-30 (LP81) | – | – | – | – | 2026-10-13 | 2026-10-13 | 2026-11-06 | 24 | – |
| Pfizer/BioNTech | 26D003 | Female | 35 | 2021-03-03 (P) | 2021-08-05 (P) | 2022-02-19 (P) | 2022-11-22 (P) | 2023-11-05 (P) | 2024-10-04 (JN1) | 2025-09-30 (LP81) | – | – | – | 2026-10-06 | 2026-10-06 | 2026-10-27 | 21 | Yes (2021-06) |
| Pfizer/BioNTech | 26D004 | Male | 42 | 2021-06-28 (NA) | 2021-07-19 (NA) | 2022-05-17 (NA) | 2022-09-03 (NA) | 2024-10-03 (JN1) | 2025-09-29 (LP81) | – | – | – | – | 2026-10-13 | 2026-10-13 | 2026-11-06 | 24 | Yes (2025-01-02) |
| Pfizer/BioNTech | 26D005 | Male | 31 | 2021-05-28 (S) | 2021-06-30 (S) | 2021-12-21 (J) | 2024-10-03 (JN1) | 2025-10-02 (LP81) | – | – | – | – | – | 2026-10-09 | 2026-10-09 | 2026-11-06 | 28 | Yes (2023-05) |
| Pfizer/BioNTech | 26D006 | Female | 39 | 2021-07-03 (M) | 2021-07-31 (M) | 2022-02-19 (M) | 2022-12-09 (P) | 2025-09-29 (LP81) | – | – | – | – | – | 2026-10-09 | 2026-10-09 | 2026-11-06 | 28 | – |
| Pfizer/BioNTech | 26D007 | Female | 25 | 2021-07-28 (M) | 2021-08-25 (M) | 2025-10-03 (LP81) | – | – | – | – | – | – | – | 2026-10-09 | 2026-10-09 | 2026-10-30 | 21 | Yes (2021-05-10) |
| Pfizer/BioNTech | 26D008 | Female | 41 | 2021-07-19 (M) | 2021-08-16 (M) | 2022-04-29 (M) | 2022-11-30 (P,BA4/5) | 2023-12-02 (P,XBB) | 2025-10-03 (LP81) | – | – | – | – | 2026-10-05 | 2026-10-05 | 2026-10-27 | 22 | Yes (2025-03-03) |
| Pfizer/BioNTech | 26D009 | Female | 53 | 2021-09-25 (P) | 2021-10-16 (P) | 2022-04-16 (P) | 2022-11-13 (P,BA4/5) | 2025-10-02 (LP81) | – | – | – | – | – | 2026-10-05 | 2026-10-05 | 2026-10-30 | 25 | Yes (2024-02-23, 2025-07-06） |
| Pfizer/BioNTech | 26D012 | Female | 28 | 2021-12-27 (P) | 2022-11-18 (P) | 2023-10-19 (P) | 2024-02-08 (P) | 2025-11-25 (P) | – | – | – | – | – | 2026-10-06 | 2026-10-06 | 2026-10-27 | 21 | – |
| Pfizer/BioNTech | 26D013 | Female | 57 | 2021-06-26 (P) | 2021-07-17 (P) | 2022-02-05 (P) | 2022-11-16PBA.4/5 | 2024-10-04 (JN1) | 2025-10-03 (LP81) | – | – | – | – | 2026-10-05 | 2026-10-05 | 2026-10-30 | 25 | – |
| Pfizer/BioNTech | 26D014 | Female | 54 | 2021-07-08 (M) | NA | NA | NA | NA | NA | 2025-11-07 | – | – | – | 2026-10-04 | 2026-10-04 | 2026-10-25 | 21 | Yes (NA) |
| Pfizer/BioNTech | 26D015 | Female | 50 | 2021-07-14 (P) | NA | NA | NA | NA | 2023-12-03 | – | – | – | – | 2026-10-04 | 2026-10-04 | 2026-10-25 | 21 | – |
| Pfizer/BioNTech | 26D016 | Female | 46 | 2021-08-01 (P) | NA | NA | NA | NA | NA | 2025-08-21 | – | – | – | 2026-10-04 | 2026-10-04 | 2026-10-25 | 21 | Yes (NA) |
| Pfizer/BioNTech | 26D017 | Male | 47 | 2021-07-10 (P) | NA | NA | NA | 2024-11-29 (MSP) | – | – | – | – | – | 2026-10-04 | 2026-10-04 | 2026-10-25 | 21 | Yes (2025-08) |
| Pfizer/BioNTech | 26D018 | Female | 48 | 2022-03-22 (M) | NA | 2024-11-29 | – | – | – | – | – | – | – | 2026-10-11 | 2026-10-11 | 2026-11-01 | 21 | Yes (2022-12-19) |
| Pfizer/BioNTech | 26D019 | Female | 49 | 2021-06-18 (P) | NA | NA | NA | NA | 2024-03-31 | – | – | – | – | 2026-10-11 | 2026-10-11 | 2026-11-01 | 21 | Yes (before 2022) |
| Pfizer/BioNTech | 26D021 | Male | 15 | 2022-03-11 (P) | NA | NA | NA | NA | 2025-11-07 | – | – | – | – | 2026-10-04 | 2026-10-04 | 2026-10-25 | 21 | Yes (NA) |
| Pfizer/BioNTech | 26D022 | Male | 13 | 2022-03-11 (P) | NA | NA | NA | NA | 2025-11-07 | – | – | – | – | 2026-10-04 | 2026-10-04 | 2026-10-25 | 21 | Yes (NA) |
| Pfizer/BioNTech | 26D023 | Male | 14 | 2022-03-19 (P) | NA | NA | NA | 2023-12-02 | – | – | – | – | – | 2026-10-04 | 2026-10-04 | 2026-10-25 | 21 | – |
| Pfizer/BioNTech | 26D024 | Female | 15 | 2022-03-12 (P) | 2022-04-09 | – | – | – | – | – | – | – | – | 2026-10-04 | 2026-10-04 | 2026-10-25 | 21 | Yes (NA) |
| Pfizer/BioNTech | 26D025 | Male | 15 | 2022-03-09 (P) | NA | NA | NA | NA | NA | 2025-08-21 | – | – | – | 2026-10-04 | 2026-10-04 | 2026-10-25 | 21 | Yes (NA) |
| Pfizer/BioNTech | 26D026 | Female | 13 | 2022-03-17 (P) | NA | NA | NA | NA | 2024-07-26 | – | – | – | – | 2026-10-04 | 2026-10-04 | 2026-10-25 | 21 | Yes (NA) |
| Pfizer/BioNTech | 26D027 | Female | 15 | 2022-03-24 (P) | NA | NA | NA | NA | NA | 2025-10-04 | – | – | – | 2026-10-04 | 2026-10-04 | 2026-10-25 | 21 | Yes (2024-07-02) |
| Pfizer/BioNTech | 26D028 | Female | 13 | 2022-03-18 (P) | NA | NA | NA | NA | NA | 2025-11-02 | – | – | – | 2026-10-11 | 2026-10-11 | 2026-11-01 | 21 | Yes (NA) |
| Pfizer/BioNTech | 26D029 | Male | 14 | 2022-04-09 (P) | NA | NA | 2024-05-30 (P) | – | – | – | – | – | – | 2026-10-04 | 2026-10-04 | 2026-10-25 | 21 | Yes (2025-08) |
| Pfizer/BioNTech | 26D030 | Male | 12 | 2022-04-05 (P) | NA | NA | NA | NA | NA | NA | NA | NA | 2026-05-30 | 2026-10-11 | 2026-10-11 | 2026-11-01 | 21 | – |
| Pfizer/BioNTech | 26D031 | Male | 14 | 2022-03-23 (P) | NA | NA | NA | NA | NA | 2024-11-29 | – | – | – | 2026-10-11 | 2026-10-11 | 2026-11-01 | 21 | Yes (NA) |
| Pfizer/BioNTech | 26D032 | Female | 15 | 2022-03-13 (P) | NA | NA | NA | NA | NA | 2025-08-02 | – | – | – | 2026-10-11 | 2026-10-11 | 2026-11-01 | 21 | Yes (NA) |
| Pfizer/BioNTech | 26D033 | Male | 15 | 2022-03-17 (P) | NA | NA | NA | NA | NA | NA | 2026-03-14 | – | – | 2026-10-11 | 2026-10-11 | 2026-11-01 | 21 | Yes (2023-06, 2025-10) |
| Pfizer/BioNTech | 26D034 | Male | 12 | 2022-03-13 (P) | NA | NA | NA | 2024-03-31 | – | – | – | – | – | 2026-10-11 | 2026-10-11 | 2026-11-01 | 21 | – |

NA, not applicable.

A, Astrazeneca; P, Pfizer/BioNTech; M, Moderna; S, Sinovac; J, Jenner; N, Novavax/Takeda; D, Daiichi-Sankyo; MSP, Meji Seika Pharma

BA1/2, BA.1/2 bivalent vaccine; BA4/5, BA.4/5 bivalent vaccine; XBB, XBB.1.5 monovalent vaccine; JN1, JN.1 monovalent vaccine; LP81, LP.8.1 monovalent vaccine

**Table S2. Primers used in this study**

| Primer name | Primer sequence (5'-to-3') | Purpose |
| --- | --- | --- |
| Omicron universal Fw | cactatagggcgaattgggtaccatgtttgtgttcctggt | Preparation of S expression plasmid |
| BA.2 WT Rv | agctccaccgcggtggcggccgctcaggtgtagtgcagtttca | Preparation of S expression plasmid |
| NB.1.8.1 S:D253S Fwd | GACACCTGGAAGCTCCTCCTCTG | Preparation of S expression plasmid |
| NB.1.8.1 S:D253S Rev | CAGAGGAGGAGCTTCCAGGTGTC | Preparation of S expression plasmid |
| NB.1.8.1 S:N417T/D420N Fwd | CCTGGACAAACAGGCACCATTGCTAACTACAACTACAAACTG | Preparation of S expression plasmid |
| NB.1.8.1 S:N417T/D420N Rev | CAGTTTGTAGTTGTAGTTAGCAATGGTGCCTGTTTGTCCAGG | Preparation of S expression plasmid |
| NB.1.8.1 S:I478T Fwd | GGCTGGCAACACCCCATGTAAGG | Preparation of S expression plasmid |
| NB.1.8.1 S:I478T Rev | CCTTACATGGGGTGTTGCCAGCC | Preparation of S expression plasmid |

**Table S3. Raw data of 50% neutralization titer**

| Group | | **B.1.1** | | **Delta** | | **BA.2** | | **XBB.1.5** | | **JN.1** | | **LP.8.1** | | **NB.1.8.1** | | **XFG** | | **BA.3.2** | | **PQ.16.1.1** | |
|---|---|---|---|---|---|---|---|---|---|---|---|---|---|---|---|---|---|---|---|---|---|
| based on age | Donor ID | Pre | Post | Pre | Post | Pre | Post | Pre | Post | Pre | Post | Pre | Post | Pre | Post | Pre | Post | | | Pre | Post |
| Adults | 26D01 | 730.8 | 1680 | 367.2 | 861.6 | 948.7 | 983.3 | 752.2 | 1089 | 476.1 | 1197 | 417.3 | 865.9 | 289.4 | 748.1 | 389.3 | 1275 | 913.3 | 465.7 | 188.2 | 1461 |
| Adults | 26D02 | 1338 | 1542 | 531.3 | 1218 | 1516 | 1865 | 533.9 | 724.4 | 378.2 | 687.5 | 195.2 | 578.6 | 196.3 | 561.2 | 117.4 | 1006 | 769.3 | 1054 | 158.7 | 415.7 |
| Adults | 26D03 | 1427 | 2396 | 646.9 | 694.1 | 1384 | 3071 | 563.4 | 920 | 337.4 | 811.9 | 141.6 | 595 | 242.4 | 841.9 | 115.3 | 808.4 | 2030 | 5321 | 245.9 | 2456 |
| Adults | 26D04 | 200.8 | 363.1 | 88.09 | 113.3 | 240.5 | 412.9 | 93.98 | 203.1 | 160.9 | 514.3 | 173.9 | 654 | 115 | 792.9 | 111.8 | 659.2 | 293.3 | 278.2 | 157.8 | 972.2 |
| Adults | 26D05 | 976.2 | 1325 | 1234 | 982.2 | 1284 | 1457 | 1393 | 1635 | 2192 | 1701 | 1258 | 2847 | 1253 | 1789 | 1442 | 2205 | 1441 | 1287 | 1423 | 4877 |
| Adults | 26D06 | 606.1 | 1283 | 325.8 | 483.5 | 606.1 | 1818 | 750.8 | 1995 | 477.8 | 1607 | 338 | 2180 | 402.3 | 1926 | 205.4 | 2394 | 376.5 | 1003 | 356.5 | 1570 |
| Adults | 26D07 | 1083 | 1192 | 813.2 | 1047 | 636.1 | 1116 | 563.9 | 721.3 | 399.6 | 1034 | 286.3 | 1227 | 183.1 | 1016 | 79.36 | 796.2 | 387.2 | 1001 | 97.22 | 531 |
| Adults | 26D08 | 703.8 | 304 | 396.9 | 116.8 | 2060 | 2420 | 2005 | 1721 | 1328 | 1302 | 1313 | 2241 | 1044 | 903.3 | 1153 | 1177 | 145.1 | 56.12 | 780.2 | 899.7 |
| Adults | 26D09 | 1112 | 2115 | 2187 | 1814 | 3404 | 14201 | 1548 | 2517 | 3025 | 9112 | 3929 | 6763 | 2774 | 12845 | 3047 | 11431 | 4025 | 823.1 | 4326 | 5411 |
| Adults | 26D12 | 366.4 | 185.1 | 329.5 | 146.6 | 258 | 198.2 | 40 | 47.34 | 1503 | 113.2 | 40 | 68.62 | 40 | 59.8 | 40 | 65.03 | 40 | 129.8 | 40 | 96.39 |
| Adults | 26D13 | 96.72 | 184.5 | 321.2 | 313.1 | 40 | 296 | 40 | 311.4 | 302.3 | 570.7 | 79.19 | 992.2 | 120.5 | 722 | 160.5 | 917.5 | 40 | 202.5 | 1120 | 644.3 |
| Adults | 26D14 | 76.59 | 72.97 | 40 | 40 | 110.8 | 123.8 | 48.39 | 65.39 | 40 | 41.39 | 40 | 42.37 | 40 | 40 | 40 | 50.63 | 40 | 40 | 40 | 43.31 |
| Adults | 26D15 | 811.1 | 864.6 | 318.6 | 436.5 | 716.1 | 1253 | 341.2 | 622.5 | 110.5 | 464.5 | 93.72 | 688.1 | 99.37 | 567.3 | 123 | 952.9 | 377.8 | 564.4 | 109.1 | 464.3 |
| Adults | 26D16 | 1687 | 2264 | 832.2 | 1190 | 977.5 | 1565 | 693.5 | 728.9 | 217 | 679.4 | 110 | 724.8 | 117.5 | 495.7 | 61.09 | 545 | 379.4 | 767.4 | 80.54 | 258.9 |
| Adults | 26D17 | 1363 | 3713 | 713 | 2289 | 1214 | 3202 | 802.4 | 3608 | 406.3 | 3491 | 758.2 | 6652 | 503.3 | 5460 | 438.3 | 5396 | 345.4 | 2107 | 164.3 | 2806 |
| Adults | 26D18 | 893.3 | 1925 | 355.1 | 1389 | 885.5 | 4669 | 214.1 | 5290 | 111.5 | 5549 | 73.86 | 6940 | 73.47 | 5705 | 55.1 | 5111 | 105.3 | 2441 | 108.3 | 6165 |
| Adults | 26D19 | 348.9 | 497.5 | 84.5 | 352.5 | 367.3 | 683.7 | 54.28 | 183.5 | 40 | 145.7 | 40 | 239.7 | 40 | 117.5 | 40 | 98.92 | 42.55 | 92.18 | 40 | 110.1 |
| Children | 26D21 | 500 | 965.1 | 189.7 | 610.1 | 885.8 | 2189 | 738.6 | 2075 | 302.8 | 1119 | 333.8 | 2545 | 280.9 | 1192 | 255.8 | 1380 | 437.3 | 1415 | 213.4 | 1135 |
| Children | 26D22 | 173.9 | 511.3 | 42.12 | 242.1 | 276.6 | 1401 | 276.8 | 1164 | 141.6 | 910.7 | 132.7 | 802.4 | 72.92 | 569.3 | 97.13 | 800.5 | 62.98 | 337.5 | 123.7 | 411 |
| Children | 26D23 | 515.9 | 3581 | 183.8 | 1727 | 489.6 | 4986 | 132.6 | 4070 | 98.93 | 3555 | 83.53 | 7961 | 44.21 | 6233 | 142.6 | 5868 | 114 | 3204 | 81.13 | 5284 |
| Children | 26D24 | 40 | 352.8 | 40 | 254.8 | 97.24 | 822 | 40 | 454.2 | 55.58 | 1293 | 40 | 1773 | 40 | 1580 | 40 | 1741 | 40 | 156.9 | 70.53 | 1718 |
| Children | 26D25 | 3034 | 2982 | 1449 | 4582 | 2451 | 3666 | 2663 | 5660 | 1925 | 3527 | 1106 | 4537 | 2655 | 4791 | 81.95 | 1885 | 3310 | 3867 | 500.5 | 1177 |
| Children | 26D26 | 1853 | 2457 | 876.9 | 2813 | 1399 | 2976 | 524.3 | 3356 | 222.9 | 2103 | 74.04 | 3106 | 354 | 2899 | 84.38 | 3024 | 440.5 | 3280 | 86.7 | 634.9 |
| Children | 26D27 | 86.33 | 135.2 | 97.23 | 485.2 | 598.2 | 1229 | 361 | 1236 | 418.3 | 1562 | 659 | 1801 | 596.6 | 1918 | 353.8 | 1319 | 209.2 | 245 | 492.6 | 1317 |
| Children | 26D28 | 348.3 | 621.9 | 255 | 363.7 | 1085 | 2099 | 622.4 | 1777 | 508.3 | 2194 | 968.2 | 3208 | 456.6 | 1773 | 331.8 | 1029 | 277.9 | 455.5 | 350.1 | 786 |
| Children | 26D29 | 570 | 7337 | 382.7 | 4082 | 604 | 8189 | 538.6 | 9258 | 769.6 | 10884 | 622.3 | 14223 | 510.6 | 12744 | 110.9 | 8322 | 408.2 | 9128 | 157.6 | 5789 |
| Children | 26D30 | 1044 | 1080 | 693.2 | 484.8 | 1381 | 1761 | 1124 | 1830 | 614.9 | 2057 | 601.8 | 1611 | 756.2 | 2349 | 486.2 | 1087 | 891 | 1548 | 423.7 | 894.5 |
| Children | 26D31 | 285.2 | 1029 | 297.8 | 645.2 | 375 | 1411 | 347.4 | 2008 | 155.7 | 2265 | 110.4 | 2548 | 95.1 | 2418 | 78.58 | 1910 | 261.8 | 1356 | 76.6 | 1096 |
| Children | 26D32 | 2308 | 2634 | 1800 | 1430 | 3610 | 2487 | 3008 | 1682 | 1370 | 954.2 | 1057 | 1020 | 810.2 | 819.7 | 363.4 | 512 | 2384 | 1413 | 272 | 470 |
| Children | 26D33 | 1056 | 615.2 | 829 | 500.1 | 1594 | 1256 | 3077 | 1327 | 3506 | 1418 | 3130 | 823.6 | 1584 | 653.3 | 1272 | 355.2 | 917.2 | 528.7 | 293.4 | 261.4 |
| Children | 26D34 | 260.2 | 677 | 155.4 | 499.7 | 399 | 815.5 | 423.3 | 1094 | 268.4 | 887.6 | 454.4 | 1341 | 396.9 | 972.1 | 473.9 | 1400 | 472.3 | 1990 | 343.9 | 1145 |

### Consortia

#### The Genotype to Phenotype Japan (G2P-Japan) Consortium


**The Institute of Medical Science, The University of Tokyo, Japan**
Naoko Misawa, Kaoru Usui, Luca Nshimura, Luo Chen, Mohammad Golam Kibria, Yiqi Huang, Yukun Zhu, Moonjong Kang, Ananporn Supataragul, Wenye Li, Yueying Zhang, Raiki Oshika, Olivia Putri, Mika Chiba, Tsuki Fukuda, Keiko Koizumi, Mizuho Ota, Eiko Ogawa, Shiho Tanaka, Yuka Ozaki, Nanako Kanai

**Hokkaido University, Japan**
Keita Matsuno, Naganori Nao, Hirofumi Sawa, Jingshu Li, Izumi Kida, Yume Mimura, Yuma Ohari, Mebuki Ito, Zixuan Guo, Yurie Taya, Shinya Tanaka, Masumi Tsuda, Lei Wang, Yoshikata Oda, Zannatul Ferdous, Kenji Shishido, Hiromi Mohri, Miki Iida, Hayato Ito

**Institute of Science Tokyo**
Kazuo Takayama, Rina Hashimoto, Sayaka Deguchi, Yoshitaka Nakata, Hiroki Futatsusako, Ayaka Sakamoto

**Tokyo Metropolitan Institute of Public Health**
Hirofumi Miyake, Hiroyuki Asakura

**Tokai University, Japan**
So Nakagawa

**Osaka University**
Junpei Ito, Arnon Plianchaisuk, Mai Suganami, Kouichirou Kitano, Moonjong Kang, Koutarou Taniguchi, Chieko Fujioka, Kaho Okumura

**Kyoto University, Japan**
Takao Hashiguchi, Tateki Suzuki, Kanako Terakado Kimura, Yoshiko Nakada-Nakura, Yukari Nakajima, Hisano Yajima

**Hiroshima University, Japan**
Takashi Irie, Takashide Fukaura

**Kyushu University, Japan**
Takasuke Fukuhara, Tomokazu Tamura, Saori Suzuki, Shuhei Tsujino, Kento Mori, Yume Kosugi, Rigel Suzuki

**Kumamoto University, Japan**
Terumasa Ikeda, Li-Yun Lin, Ryo Shimizu, Sharee Leong, Shuzo Matsushita, Takeo Kuwata, Takamasa Ueno, Mako Toyoda, Chihiro Motozono, Yoshiki Aritsu, Takeshi Nakama

**University of Miyazaki, Japan**
Akatsuki Saito, Napatsorn Suwongsaksri, Namiko Saito, Kazuha Kyushima, Anon Kosaka, Yuri Fukushima, Yuika Houri, Tomoko Nishiuchi

**Charles University, Czechia**
Jiri Zahradnik, Prokopios, Andrikopoulos, Miguel Padilla-Blanco, Aditi Konar, Ruojin Tuan

**Institut Pasteur, France**
Spyros Lytras

### Acknowledgments


We would like to thank all members of The Genotype to Phenotype Japan (G2P-Japan) Consortium. We thank Kenzo Tokunaga (National Institute of Infectious Diseases, Japan) for sharing materials, and Mika Chiba, Tsuki Fukuda, Keiko Koizumi, Mizuho Ota (Division of Systems Virology, University of Tokyo, Japan) for supporting experimental assays.
